# Functional connectome individuality manifests as hierarchical expression and idiosyncratic fingerprints

**DOI:** 10.64898/2026.12.01.770674

**Authors:** Zeyuan Wang, Xingjian Liu, Ke Liu, Hebing Chen, Rui Liu, Yongxi Zhang, Yuan Feng, Dan Li, Jingjing Zhou, Yu Sun, Gang Wang

## Abstract

Human functional connectomes exhibit pronounced individual variation despite sharing a macroscale cortical hierarchy. How connectome individuality relates to this hierarchy remains unclear. Here, we reveal two complementary manifestations of connectome individuality within and beyond a shared functional architecture. Using a multisite dataset comprising 3,156 resting-state fMRI scans, we resolved this architecture into five hierarchically organized functional bases. These bases exhibit distinct network topologies along the sensory–association axis—star-like at the transmodal end and mesh-like at the unimodal end. Coefficients on functional bases capture how individual functional connectivity (FC) is expressed at distinct levels of the cortical hierarchy. These hierarchical expression profiles show high within-scan consistency and greater within–between individual separation than original FC, providing a reliable representation for macroscale functional comparisons. Across mental states and treatment timescales, functional reconfiguration varies systematically in magnitude along the cortical hierarchy. Idiosyncratic fingerprints are retained in residual connectivity beyond hierarchical expression, enabling more accurate individual identification than original FC across mental states and over time. These findings establish a link between connectome individuality and the cortical hierarchy while distinguishing comparability and identifiability as complementary properties of individual functional organization.

## 1 Introduction

Functional connectivity (FC) has deepened our understanding of brain function by characterizing whole-brain functional interactions while capturing the distinctive signatures of individual brains.^1,2^ Yet this fine-grained characterization has not yielded an equally comprehensive understanding of how brains differ. FC varies extensively across individuals^1,3^ and undergoes continuous spontaneous fluctuations,^4,5^ making observed differences difficult to integrate and interpret.^6^ This challenge is particularly consequential as human neuroscience increasingly relies on group comparisons to investigate cognition and psychiatric disorders.^7^ In psychiatric neuroimaging, for example, extensive reports of FC alterations have yet to yield reproducible biomarkers or a coherent understanding of disorder neurobiology.^8–11^ A more integrative account of how brains differ therefore requires moving beyond the characterization of individual connections towards uncovering the principles that organize connectome individuality.

The macroscale cortical hierarchy may play an important role in shaping connectome individuality. Previous advances have revealed that cortical FC exhibits a hierarchical organization characterized by functional gradients, most prominently along the sensory–association (SA) axis extending from unimodal sensory to transmodal association cortex.^12,13^ Although these gradients exhibit individual differences and variability, their overall organization remains highly conserved.^13,14^ This shared hierarchy provides a common reference across multiple dimensions of brain organization, from cortical microarchitecture and molecular specialization^15,16^ to white-matter connectivity associated with cognition and neurodevelopment,^17^ as well as the variability and cofluctuation dynamics of functional networks.^18,19^ Yet whether this organizing principle extends to connectome individuality remains unclear.

We hypothesized that individual connectomes reflect distinct combinations of functional expression at different levels of the cortical hierarchy. Each level, from unimodal to transmodal, is represented by a distinct global connectivity pattern, termed a functional basis. Establishing this link requires not only identifying reproducible functional bases and defining their positions along the cortical hierarchy, but also demonstrating that their expression captures meaningful characteristics of individual connectomes. This shared architecture would, in turn, provide a global reference for comparing individual brains, allowing characterization of functional variations along the cortical hierarchy. Given that individual identifiability is a fundamental property of functional connectomes, its preservation within hierarchical expression or beyond it as residual connectivity warrants further examination. A comprehensive understanding of connectome individuality therefore calls for a unified account supported by convergent findings across diverse contexts.

To test this hypothesis, we drew on resting-state fMRI data from a large multisite cohort. Decomposition of population-level FC revealed five reproducible functional bases that are largely conserved across populations, acquisition sites and cortical parcellations. These bases exhibit a systematic organization along the SA axis, supported by convergent evidence from functional gradients, network topology and structural connectome harmonics. We then used this shared architecture as a global reference for characterizing individual connectomes, examining both hierarchical expression within the architecture and residual connectivity beyond it. By extending our analyses across mental states, acquisition conditions and treatment follow-up, we sought to establish the respective roles of these two representations in understanding connectome individuality. Our analyses reveal two complementary manifestations of connectome individuality: hierarchical expression that enables reliable macroscale comparisons, and idiosyncratic fingerprints retained in residual connectivity that support individual identification. These findings extend the organizing role of the cortical hierarchy to connectome individuality while revealing a distinction between the properties of comparability and identifiability.

## 2 Results

We analyzed 3,156 resting-state fMRI scans acquired at ten sites as part of the Prospective Cohort Study of Depression (PROUD),^20^ spanning baseline, 8-week and 1-year follow-up assessments (Fig. 1a; Extended Data Table 1, panel A). For each scan, we constructed cortical FC using the Schaefer 400 parcellation and separated it into non-negative and negative portions. In a discovery cohort of 518 participants from Site 1, we derived four functional bases by applying non-negative matrix factorization (NMF) to non-negative FC and a fifth, antagonistic basis by averaging negative FC across participants. We evaluated the stability and generalizability of these bases across populations, acquisition sites, and brain atlases, and characterized their hierarchical organization through network topology, functional gradients, and structural connectome harmonics (Fig. 1b). We then represented individual FC by five coefficients quantifying hierarchical expression and by residual connectivity beyond the shared architecture. Across halves of the same scan, we compared these two representations with original FC in terms of within-individual consistency, between-individual similarity, and individual identification (Fig. 1c). To evaluate transferability, we used the independent RMP Rumination fMRI Dataset,^21,22^ which comprises 492 scans from 41 participants, each scanned on three scanners during four mental states (Fig. 1d). For each scan in this dataset, we estimated hierarchical expression by least-squares projection onto the fixed discovery bases (Fig. 1e). Finally, we examined how hierarchical expression varied across mental states in the independent cohort and with symptom improvement in the clinical cohort, and how well residual connectivity preserved individual fingerprints across scanners, mental states, and follow-up visits (Fig. 1f).

**Fig 1.**
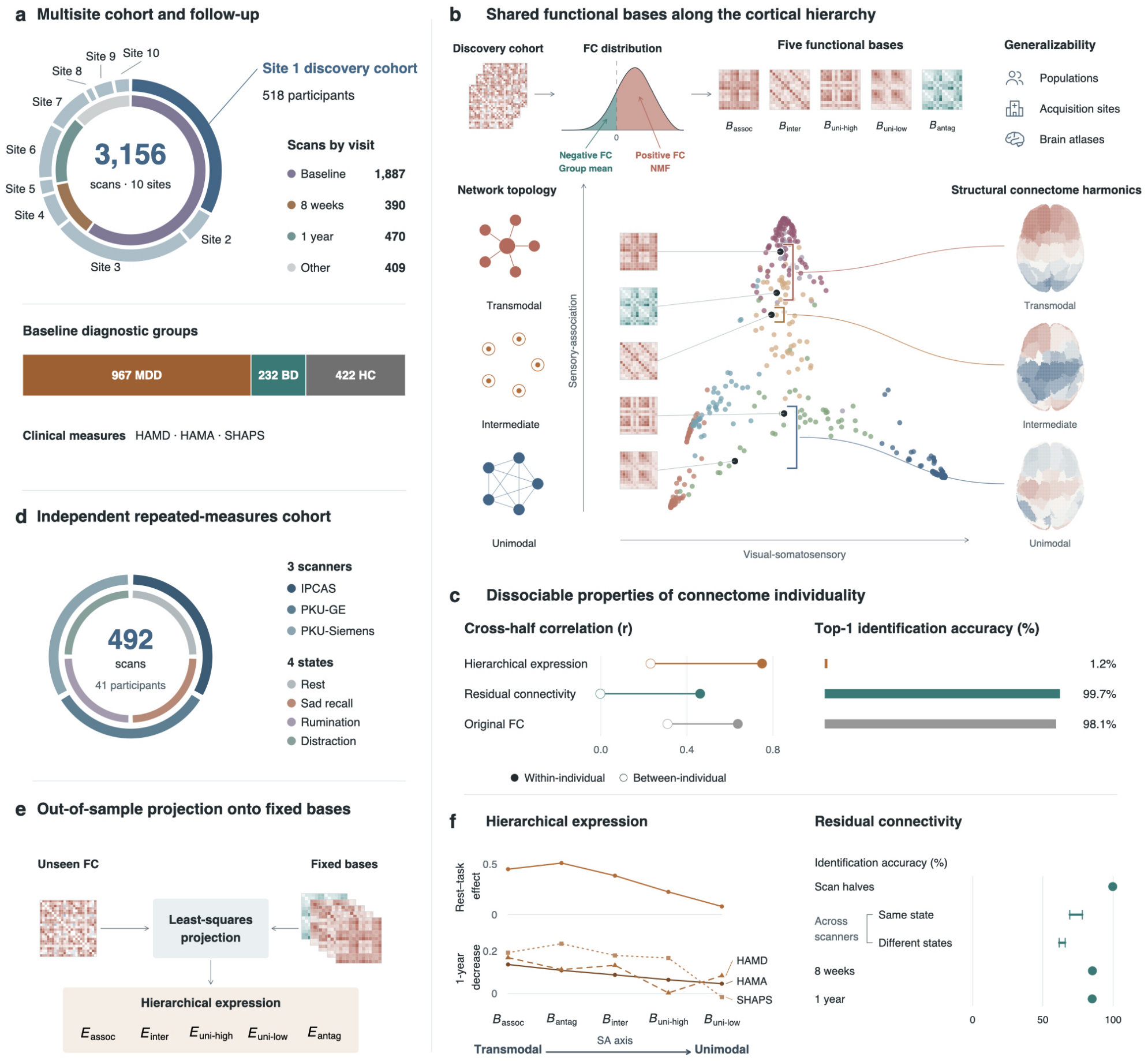
Mapping connectome individuality within and beyond the shared hierarchical architecture. **a,** The imaging sample comprised 3,156 resting-state functional MRI scans from ten sites in the Prospective Cohort Study of Depression (PROUD). The outer ring shows scans by acquisition site. The inner ring shows 1,887 baseline, 390 eight-week, 470 one-year and 409 other scans. Site 1 contributed 518 participants to the discovery cohort. The bar shows the sample sizes for the baseline clinical comparison: 967 participants with major depressive disorder (MDD), 232 with bipolar disorder (BD) and 422 healthy controls (HC). **b,** Non-negative matrix factorization of non-negative functional connectivity (FC) yielded four shared bases. Averaging negative FC across participants yielded a fifth, antagonistic basis. The bases were characterized by their network topology, positions along cortical gradients and correspondence with structural connectome harmonics. Generalizability was assessed across populations, acquisition sites and brain atlases. **c,** Within-individual consistency, between-individual similarity and individual identification across halves of the same resting-state scan. Filled and open circles show median within- and between-individual correlations, respectively, for hierarchical expression, residual connectivity and original FC. Bars show top-1 identification accuracy. **d,** In an independent repeated-measures cohort, 41 participants were each scanned on three scanners during four mental states (rest, sad recall, rumination and distraction), yielding 492 scans. **e,** Least-squares projection of an unseen FC matrix onto the fixed discovery bases yields five coefficients that quantify individual hierarchical expression. **f,** Hierarchical expression and residual connectivity across states and follow-up visits. Left, the five bases are ordered from transmodal to unimodal along the sensory–association axis. The upper line shows absolute paired rest–task effect sizes (*|d_z_|*) averaged across scanners. The lower lines show correlations between absolute changes in basis expression and one-year decreases in Hamilton Anxiety Rating Scale (HAMA), Hamilton Depression Rating Scale (HAMD) and Snaith–Hamilton Pleasure Scale (SHAPS) scores. Right, residual-connectivity identification accuracy is shown across scan halves, across scanners in the same or different mental states, and from baseline to eight weeks (380 pairs) or one year (446 pairs). Horizontal ranges span the accuracies across state combinations.

### 2.1 Five reproducible functional bases establish a shared connectome architecture

We first sought to identify a reproducible set of functional bases from population-level FC. Using data from Site 1, we decomposed the non-negative portion of FC into four functional bases, termed Transmodal Association (*B*_assoc_), Intermediate Hierarchical (*B*_inter_), Higher Unimodal (*B*_uni−high_), and Lower Unimodal (*B*_uni−low_; Fig. 2a–d). A complementary negative functional basis, termed Transmodal Antagonistic (*B*_antag_), was derived by averaging negative FC across individuals (Fig. 2e). Determining the appropriate number of non-negative bases required balancing reproducibility against distinctiveness. We therefore introduced the Consistent-Distinctive Index (CDI), which quantifies the separation between matched and unmatched bases derived from independent samples. Across model orders *k* = 3–8, CDI peaks at *k* = 4 (0.172) before dropping sharply to − 0.506 at *k* = 5, with no further improvement at higher model orders (Fig. 2f). The cross-sample correlation matrices show a lack of clear matching between independently derived bases at higher model orders, suggesting an upper limit on the number of reproducible bases. The complete set of five functional bases exhibits one-to-one correspondence between independently derived solutions from two non-overlapping halves (*n* = 259 participants per half), with matched correlations ranging from *r* = 0.85 to 0.97 (Extended Data Fig. 1).

**Fig 2.**
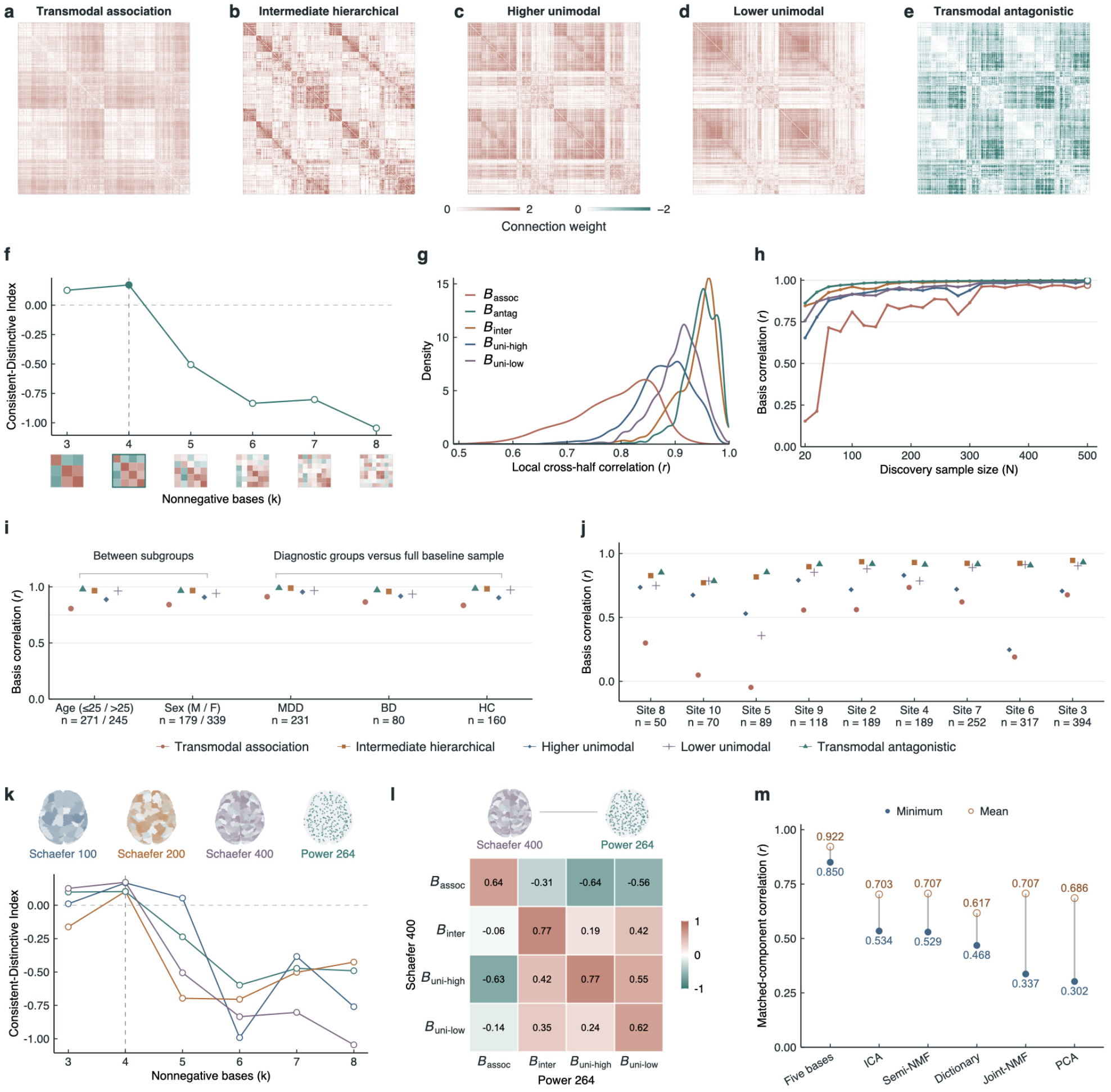
Five shared functional bases are reproducible across populations, sites and brain atlases. **a–e,** Five functional bases derived from the discovery cohort (*n* = 518 participants) using the Schaefer 400-region parcellation. Non-negative matrix factorization (NMF) of non-negative functional connectivity (FC) yielded four bases: transmodal association (**a**), intermediate hierarchical (**b**), higher unimodal (**c**) and lower unimodal (**d**). The transmodal antagonistic basis (**e**) was derived from population-averaged negative FC. Colours indicate connection weights. **f,** Selection of the number of non-negative bases (*k*). The Consistent-Distinctive Index (CDI), calculated as the minimum correlation between matched bases minus the maximum correlation between unmatched bases across independent sample halves, peaks at *k* = 4. Matrices show cross-half basis correlations at each model order. **g,** Local reproducibility of the five bases across sample halves. Curves show distributions of correlations between corresponding overlapping 20 × 20 windows in the basis matrices (1,521 windows per basis). **h,** Convergence of basis estimates with increasing discovery sample size (*n* = 20 to 500, in increments of 20). **i,** Basis correspondence between age and sex subgroups, and between diagnostic groups and the full baseline sample. MDD, major depressive disorder; BD, bipolar disorder; HC, healthy controls. **j,** Correspondence between discovery bases and those independently estimated at nine additional acquisition sites, ordered by retained sample size. Colours and symbols in **i, j** distinguish the five bases. **k,** Model-order selection across four atlases, with CDI consistently peaking at four non-negative bases. **l,** Cross-atlas correspondence between the four non-negative bases derived using Schaefer 400-region (rows) and Power 264-region (columns) atlases, assessed after mapping onto the six common functional network classes. Diagonal entries indicate matched bases. **m,** Split-half reproducibility of the five functional bases compared with five alternative decomposition methods: independent component analysis (ICA), Semi-NMF, dictionary learning, Joint-NMF and principal component analysis (PCA). Filled and open circles indicate the minimum and mean correlations across matched components, respectively.

Beyond global correspondence, we examined the reproducibility of local connectivity patterns and its dependence on sample size. We compared corresponding 20 × 20 windows across the two halves of each 400 × 400 basis weight map (see Extended Data Fig. 2 for an example from the higher unimodal basis). Across 1,521 overlapping windows per basis, mean local correlations range from 0.786 ± 0.076 to 0.947± 0.030 (mean ± s.d.; Fig. 2g). Evaluated across progressively larger samples (from *n* = 20 in increments of 20), basis stability is sensitive to cohort size at small sample sizes (mean *r* = 0.655 at *n* = 20) but converges rapidly as sample size increases, exceeding *r* = 0.810 at *n* = 100 and reaching *r* = 0.953 ± 0.024 at *n* = 300 (Fig. 2h).

To further assess the generalizability of these functional bases, we independently derived them across subgroups defined by sex (male and female), age (above and below 25 years), and clinical status (major depressive disorder [MDD], bipolar disorder [BD], and healthy controls [HC]). The derived bases show high correspondence with those from the reference sample (mean *r* = 0.934 ± 0.011 [s.e.m.]; Fig. 2i), indicating that their organization is largely conserved across demographic and clinical populations. This correspondence extends to nine additional acquisition sites (mean *r* = 0.788), although reproducibility varies across sites (Fig. 2j).

The robustness of these functional bases to cortical parcellation was assessed in terms of both model order and connectivity patterns. Across three alternative atlases (Schaefer 100, Schaefer 200, and Power 264), CDI consistently favors four non-negative bases (CDI = 0.167, 0.104, and 0.103, respectively; Fig. 2k). The four non-negative bases show similar connectivity patterns across the Schaefer 100 and 200 parcellations (Extended Data Fig. 3) and the Schaefer 400 parcellation (Fig. 2a–d). Mapping the bases derived using Schaefer 400 and Power 264 onto the six common functional network classes reveals a clear one-to-one correspondence between the two atlases, with matched correlations ranging from *r* = 0.623 to 0.772, exceeding the maximum unmatched correlation (*r* = 0.550; Fig. 2l).

**Fig 3.**
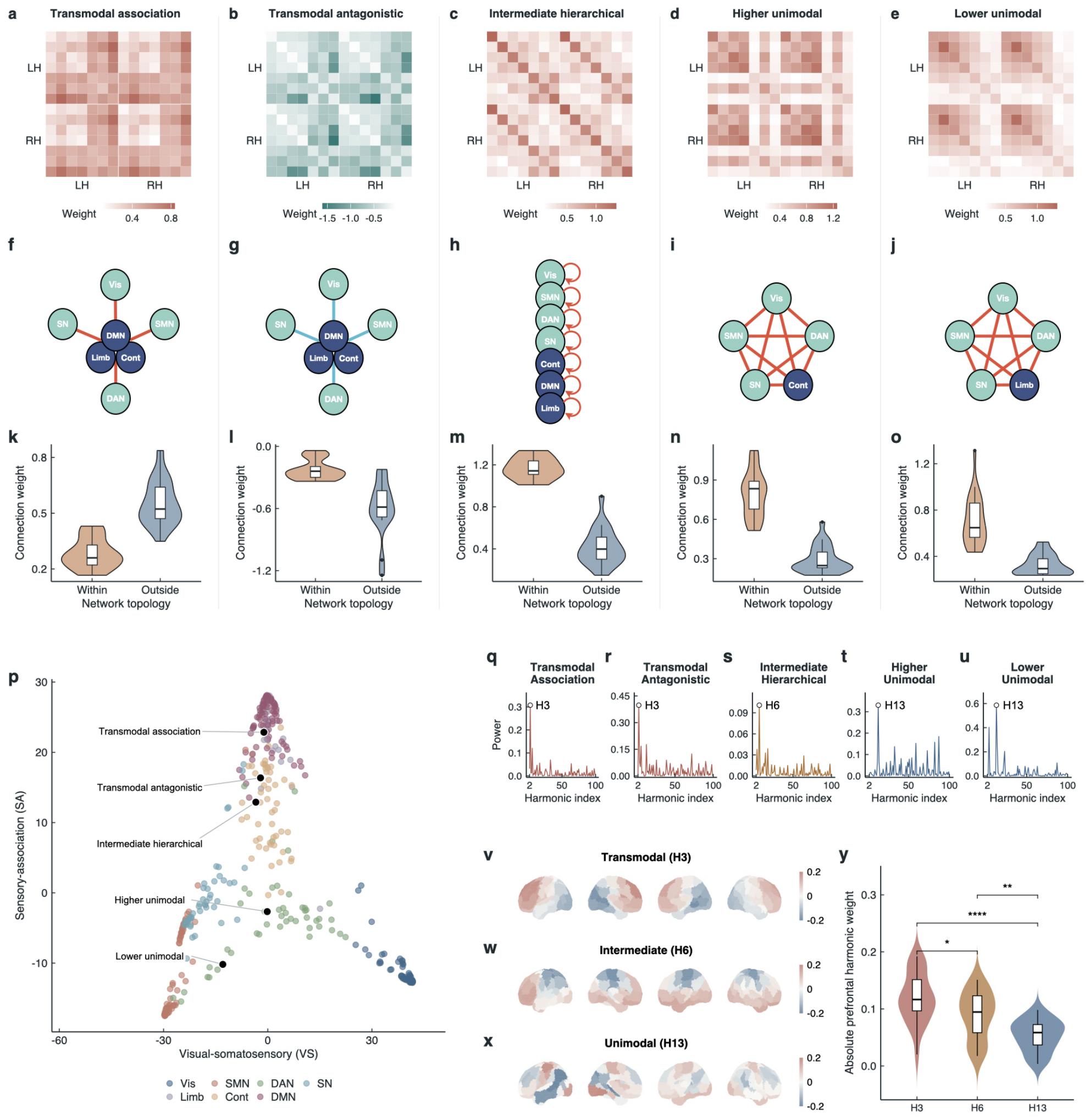
Functional bases span the sensory–association axis with distinct network topologies and structural harmonic associations. **a–e,** Network-level connectivity patterns. Mean connectivity weights within and between the seven canonical Yeo networks in each hemisphere for the transmodal association (**a**), transmodal antagonistic (**b**), intermediate hierarchical (**c**), higher unimodal (**d**) and lower unimodal (**e**) functional bases. Coral and teal indicate positive and negative weights, respectively. LH, left hemisphere; RH, right hemisphere. **f–j,** Schematic network topologies corresponding to **a–e**. Dark-blue nodes represent the default mode (DMN), limbic (Limb) and control (Cont) networks, whereas light-teal nodes represent the visual (Vis), somatomotor (SMN), dorsal attention (DAN) and salience (SN) networks. Coral and blue edges indicate positive and negative connectivity, respectively. Edges connecting different nodes represent between-network connectivity, whereas self-loops indicate within-network connectivity. **k–o,** Violin plots comparing connectivity weights between cortical parcels within and outside the network topology of each functional basis. **p,** Positions of the five functional bases in the visual–somatosensory (VS) and sensory–association (SA) gradient space, calculated as centroids weighted by absolute regional connectivity strength. **q–u,** Associations with structural connectome harmonics. Power spectra of the five functional bases across structural connectome harmonics. Open circles mark peak power at harmonic 3 (H3) for the two transmodal bases, harmonic 6 (H6) for the intermediate basis and harmonic 13 (H13) for the two unimodal bases. **v–x,** Cortical patterns of structural connectome harmonics associated with transmodal (H3; **v**), intermediate (H6; **w**) and unimodal (H13; **x**) functional bases. Colours indicate signed harmonic weights. **y,** Declining prefrontal weighting from transmodal (H3) to intermediate (H6) and unimodal (H13) harmonics across 24 prefrontal parcels. Brackets indicate two-sided paired *t*-tests, uncorrected for multiple comparisons (*^*^P <* 0.05, *^**^P <* 0.01, *\*\*\*\*P <* 0.0001).

Finally, we compared the reproducibility of the five functional bases with other common dimensionality reduction methods and NMF variants, including principal component analysis (PCA), independent component analysis (ICA), dictionary learning, Semi-NMF, and Joint-NMF. For a matched comparison, all methods were evaluated at *k* = 5, with reproducibility assessed on two non-overlapping samples using the mean and minimum correlations between matched bases. NMF achieves the highest mean correspondence and minimum matched-basis correlation (*r* = 0.85), exceeding the next-best method, ICA (*r* = 0.534), by 59.1% in the latter measure (Fig. 2m). Together, these results establish a reproducible set of functional bases that remains largely conserved across populations, acquisition sites, and brain atlases, providing a stable shared reference for investigating individual connectomes.

### 2.2 Functional bases exhibit distinct network topologies along the cortical hierarchy

At the scale of the seven canonical Yeo networks, the five bases exhibit distinct network-level topologies (Fig. 3a–e). The two transmodal bases, *B*_assoc_ and *B*_antag_, exhibit star-like topologies with opposing connectivity polarities, anchored in the default mode, limbic, and control networks and extending towards visual, somatomotor, dorsal attention, and salience networks (Fig. 3f,g,k,l). By contrast, *B*_inter_ shows a predominantly self-contained organization, with connectivity concentrated within individual functional networks (Fig. 3h,m). The two unimodal bases, *B*_uni−high_ and *B*_uni−low_, exhibit mesh-like topologies characterized by distributed interactions among multiple networks (Fig. 3i,j,n,o). Both involve the visual, somatomotor, dorsal attention, and salience networks, with additional contributions from the control network in *B*_uni−high_ and the limbic network in *B*_uni−low_.

To determine how these topologies relate to the cortical hierarchy, we mapped the five bases into the functional gradient space defined by the SA and visual–somatosensory (VS) axes. Their locations reveal a systematic ordering along the SA axis (Fig. 3p). Together, their hierarchical positions and network topologies informed the nomenclature of the five bases: the two association-centered, star-like bases were termed “Transmodal Association” (*B*_assoc_) and “Transmodal Antagonistic” (*B*_antag_), distinguished by their opposing connectivity polarities; the centrally positioned basis with predominantly within-network connectivity was termed “Intermediate Hierarchical” (*B*_inter_); and the two mesh-like bases toward the unimodal end were designated “Higher Unimodal” (*B*_uni−high_) and “Lower Unimodal” (*B*_uni−low_), according to their relative positions along the SA axis.

We further investigated how this hierarchical organization corresponded to structural connectome harmonics derived from diffusion MRI. Harmonic power spectra reveal three dominant modes associated with the five functional bases (Fig. 3q–u). The two transmodal bases are predominantly associated with Harmonic 3 (H3), the intermediate basis with Harmonic 6 (H6), and the two unimodal bases with Harmonic 13 (H13). These harmonic modes exhibit distinct anatomical distributions, with progressively reduced prefrontal involvement from H3 to H6 and H13 (Fig. 3v–x). Across prefrontal regions, absolute harmonic weights are significantly lower for H6 than H3 (paired *t*-test, *t* = 2.699, *P* = 0.01), and for H13 than both H3 (*t* = 8.313, *P* = 2.2 × 10^−8^) and H6 (*t* = 3.425, *P* = 0.002; Fig. 3y). Together, these convergent features establish the five bases as a coherent hierarchical reference space for individualized functional representation.

### 2.3 Hierarchical expression and residual connectivity dissociate comparability from identifiability

Within the shared architecture, individual functional expression was quantified by five coefficients: four obtained from NMF decomposition of non-negative FC and one estimated by least-squares projection onto the negative basis (Fig. 4a). Connectivity beyond the shared architecture was represented as residual connectivity, calculated by subtracting the five-basis reconstruction from the original FC. For each resting-state scan, we divided the blood oxygen level-dependent (BOLD) time series into two non-overlapping halves and independently derived hierarchical expression profiles and residual connectivity from each half (Fig. 4b). This within-scan design reduced external confounding and enabled a direct comparison of three representations—hierarchical expression profiles, residual connectivity, and original FC—under matched conditions.

**Fig 4.**
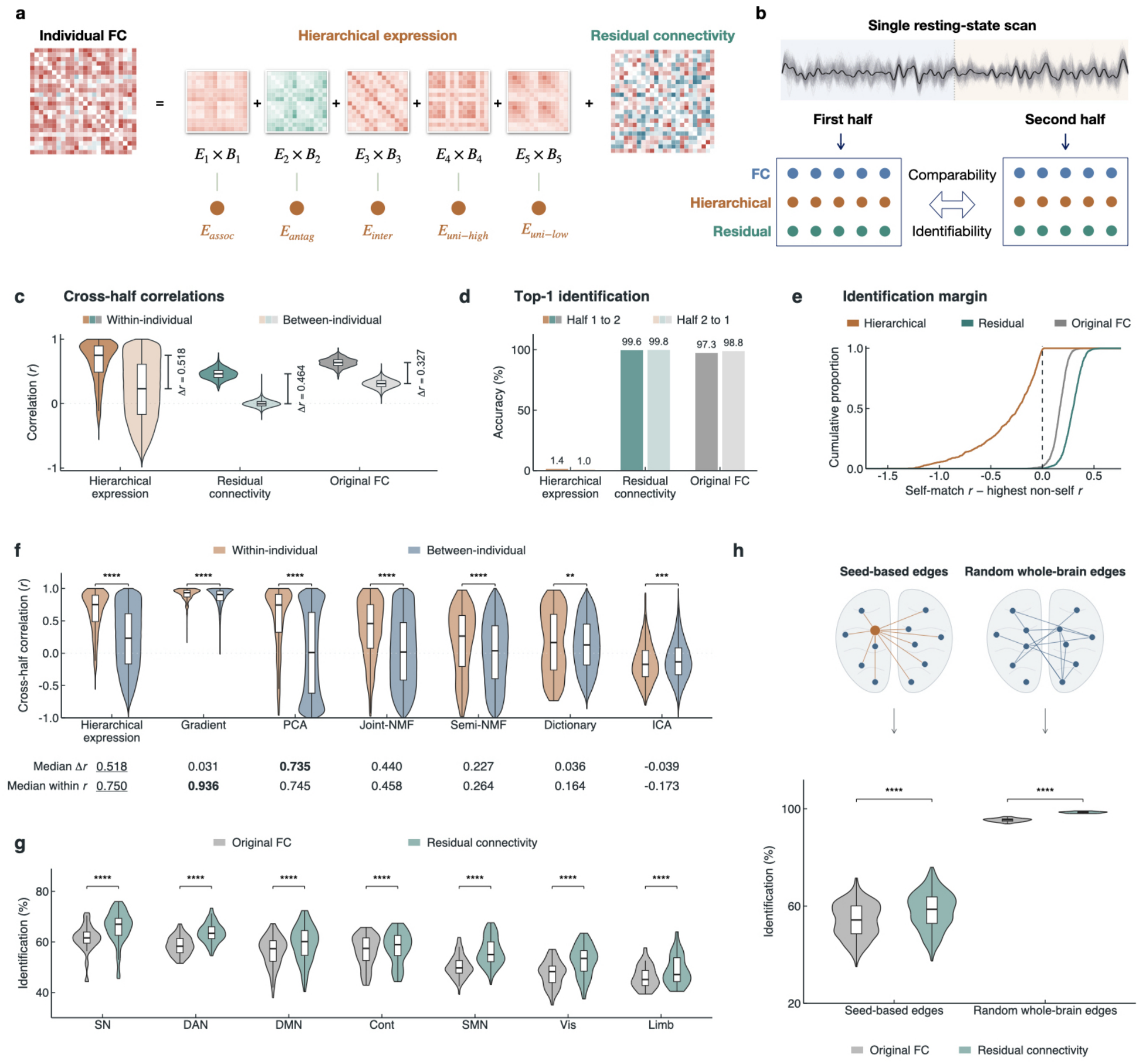
Hierarchical expression improves comparability whereas residual connectivity enhances individual identification. **a,** Decomposition of individual functional connectivity (FC) into hierarchical expression, represented by five functional basis coefficients, and residual connectivity beyond the shared architecture. **b,** Within-scan evaluation of comparability and identifiability. Each resting-state scan was divided into two temporal halves to compare hierarchical expression, residual connectivity and original FC across 518 participants. **c,** Within- and between-individual cross-half correlations for the three representations. Dark and pale violins indicate within- and between-individual correlations, respectively. Vertical lines indicate the difference between their medians (Δ*r*). **d,** Bidirectional top-1 individual identification accuracy across scan halves. Bars indicate the two matching directions, with percentages shown above. **e,** Cumulative distributions of identification margins, defined as the self-match correlation minus the highest non-self correlation. **f,** Comparison of hierarchical expression with representations derived from functional gradients, principal component analysis (PCA), two variants of non-negative matrix factorization (NMF; Joint-NMF and Semi-NMF), dictionary learning and independent component analysis (ICA). Violin plots show within- and between-individual cross-half correlations. Summary rows report median within-individual correlations and within–between median differences (Δ*r*). Bold and underlined values indicate the highest and second-highest values, respectively. **g,** Regional distribution of individual identification accuracy based on the 399 connections associated with each of the 400 cortical parcels, grouped by canonical functional network, for original FC and residual connectivity. **h,** Individual identification using region-centred versus randomly distributed connections. Accuracy was evaluated using 399 connections associated with each cortical parcel (400 seeds) or 399 randomly sampled whole-brain connections (30 sets), averaged across matching directions. Schematics illustrate the two sampling strategies. Significance in **f–h** was assessed using two-sided paired *t*-tests of participant-level summaries (*n* = 518), with Benjamini–Hochberg correction within each panel (*^**^q <* 0.01, *^***^q <* 0.001, *\*\*\*\*q <* 0.0001). SN, salience network; DAN, dorsal attention network; DMN, default mode network; Cont, control network; SMN, somatomotor network; Vis, visual network; Limb, limbic network.

Cross-half correlations reveal distinct patterns of within-individual consistency and between-individual separability across the three representations (Fig. 4c). Hierarchical expression profiles exhibit the highest within-individual consistency and largest within–between separation (median *r* = 0.750 vs. 0.231; Δ*r* = 0.518), compared with original FC (*r* = 0.637 vs. 0.310; Δ*r* = 0.327). Residual connectivity shows lower within-individual consistency and near-zero between-individual similarity (*r* = 0.462 vs. − 0.002; Δ*r* = 0.464). In contrast, individual identifiability shows the reverse ranking, with residual connectivity achieving the highest top-1 identification accuracy (99.71%), followed by original FC (98.07%) and hierarchical expression profiles (1.16%; Fig. 4d). Consistently, identification-margin distributions show that residual connectivity more reliably distinguishes each individual from their closest alternative match, whereas hierarchical expression profiles rarely yield a positive margin (Fig. 4e). These comparisons uncover complementary aspects of connectome individuality within and beyond the shared architecture.

We next compared individual representations derived from alternative dimensionality-reduction methods and functional gradients. Except for ICA, all methods show significantly greater within-individual than between-individual similarity (Fig. 4f). Gradient-derived representations exhibit the highest within-individual consistency (median *r* = 0.936), but also high between-individual similarity (*r* = 0.905). Hierarchical expression profiles rank second in within-individual consistency (*r* = 0.750), slightly higher than PCA (*r* = 0.745). PCA achieves the largest within–between separation (*r* = 0.745 vs. 0.010; Δ*r* = 0.735). The two NMF variants, Joint-NMF and Semi-NMF, show smaller separations (Δ*r* = 0.440 and 0.227, respectively). High within-individual consistency and between-individual separability are therefore not unique to NMF, despite the greater generalizability of its functional bases.

Given the superior identifiability of residual connectivity, we further investigated how individual-specific information was distributed across the connectome. For the 399 connections associated with each cortical region, residual connectivity consistently outperforms original FC across the seven networks (mean improvements of 1.29–5.86 percentage points; all *q <* 0.001 after Benjamini–Hochberg (BH) correction; Fig. 4g). Identification accuracy is generally highest in the salience and dorsal attention networks, followed by the default mode and control networks, and lower in the somatomotor, visual, and limbic networks. We then compared these region-centered connections with an equal number of randomly sampled whole-brain connections. Randomly distributed connections yield substantially higher identification accuracy, while residual connectivity maintains its advantage over original FC under both sampling schemes (mean improvements of 4.03 and 3.18 percentage points, respectively; both *q <* 0.001; Fig. 4h). These findings suggest that individual-specific information is broadly distributed across the connectome rather than concentrated within particular regions or networks.

These analyses reveal two complementary manifestations of connectome individuality: hierarchical expression within a shared reference space and idiosyncratic fingerprints distributed across residual connectivity. The former supports reliable comparisons across individuals, whereas the latter enables highly accurate individual identification.

### 2.4 Mental states reveal graded and selective changes in hierarchical expression

On the independent repeated-measures dataset, we examined three aspects of the framework: the transferability of functional bases to unseen connectomes through out-of-sample projection, the preservation of complementary properties of connectome individuality across scanners, and the variation in hierarchical expression across mental states. To estimate individual expression coefficients, we projected each participant’s non-negative FC onto the four fixed NMF bases using ordinary least squares. In the discovery cohort, we compared the four projection-derived expression coefficients with their NMF-derived counterparts for each participant (one participant shown in Extended Data Fig. 4a). The within-participant Pearson correlations are high across the cohort (mean *r* = 0.993, s.d. = 0.014, *n* = 518; Extended Data Fig. 4b). We then applied this approach to the independent dataset using the fixed Schaefer 100 functional bases, yielding hierarchical expression profiles and residual connectivity for each scan (Fig. 5a).

**Fig 5.**
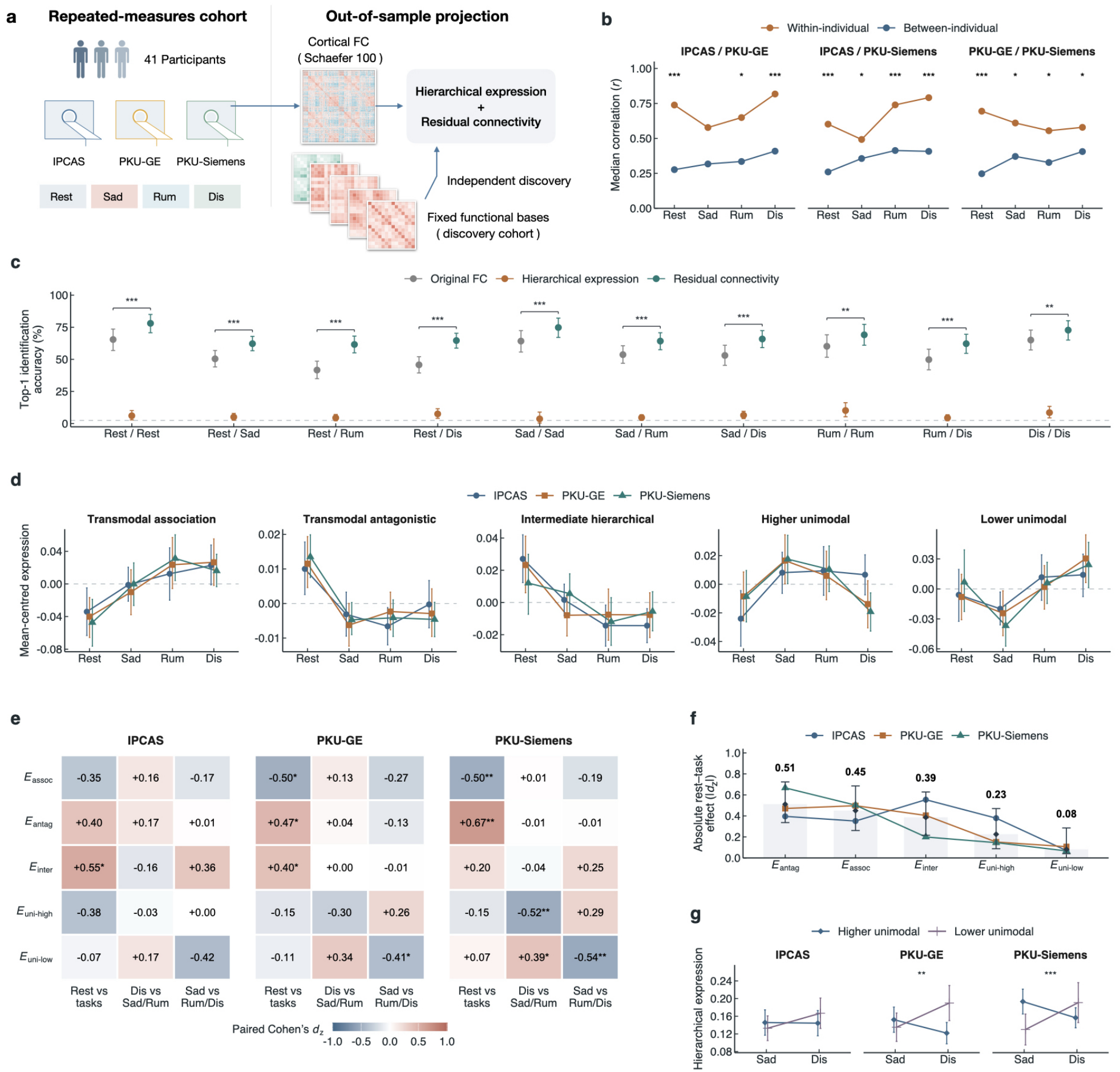
Hierarchical expression varies across mental states while individual fingerprints persist across scanners. **a,** Independent repeated-measures cohort of 41 participants scanned on three scanners during rest, sad recall, rumination and distraction. Individual hierarchical expression profiles and residual functional connectivity (FC) were obtained by projection onto fixed functional bases. **b,** Cross-scanner consistency of hierarchical expression profiles. Lines show median within-individual and between-individual correlations across the three scanner pairs and four mental states. **c,** Cross-scanner individual identification across mental states. Bidirectional top-1 identification accuracy for original FC, hierarchical expression and residual connectivity, averaged across scanner pairs and matching directions. Error bars indicate 95% confidence intervals (CIs); the dashed line indicates chance accuracy (1/41). **d,** State-dependent hierarchical expression of the five functional bases. Lines show mean expression across participants after centring each coefficient by its four-state mean, separately for each scanner. Error bars indicate 95% bootstrap CIs. **e,** State-dependent changes in hierarchical expression. Heatmaps show paired Cohen’s *d_z_* for three contrasts: rest versus task states, distraction versus sad recall and rumination, and sad recall versus rumination and distraction. The antagonistic coefficient was sign-reversed before analysis. **f,** Hierarchical distribution of rest–task effects. Lines show the absolute paired effect sizes (*|d_z_|*) across the five functional bases for each scanner. Grey bars and black diamonds indicate the mean across scanners, with 95% participant-bootstrap CIs. **g,** Distinct state-dependent responses of higher and lower unimodal expression during sad recall and distraction. Points indicate mean expression, with 95% CIs. Asterisks indicate basis-by-state interactions. All tests were two-sided. Significance was assessed using paired Wilcoxon signed-rank tests in **b**, paired *t*-tests in **c,e**, and one-sample *t*-tests of within-participant interaction contrasts in **g**. Benjamini–Hochberg correction was applied across 12 comparisons in **b**, 10 in **c**, 15 per scanner in **e**, and three in **g**. Asterisks indicate adjusted significance (*^*^q <* 0.05, *^**^q <* 0.01, *^***^q <* 0.001).

We first evaluated the consistency of hierarchical expression profiles across scanners. Across four mental states and three scanner pairs, within-individual correlations are consistently higher (median *r* = 0.492–0.818) than between-individual correlations (*r* = 0.247–0.413; Fig. 5b). This difference is significant in 11 of 12 comparisons (paired Wilcoxon signed-rank tests; BH-adjusted *q <* 0.05). Identification performance differs markedly between representations. Across all ten within-state and cross-state combinations, residual connectivity achieves significantly higher cross-scanner identification accuracy than original FC (61.6–78.0% vs. 41.7–65.4%; improvements of 7.7–19.9 percentage points; paired *t*-tests; BH-adjusted *q <* 0.01), whereas identification using hierarchical expression profiles remains substantially lower (Fig. 5c). Thus, individual-specific information is preserved across acquisition conditions and mental states, with the strongest identifiability retained in residual connectivity.

We next examined how changes in hierarchical expression were organized across mental states. Across scanners, rest–task differences are more pronounced than differences among task conditions (mean absolute paired effect sizes, |*d_z_*|= 0.331 vs. 0.165–0.221; Fig. 5d,e). Relative to rest, task states generally show increased transmodal association expression and decreased antagonistic and intermediate expression, with broadly consistent directions across scanners. Averaged across task conditions, these changes are significant for each of the three higher-order bases in two of the three scanners (paired *t*-tests; BH-adjusted *q* = 0.0017–0.0499). Notably, the magnitude of rest–task differences declines across successive hierarchical levels, from transmodal to intermediate and unimodal bases (mean |*d_z_*|= 0.481, 0.386, and 0.153, respectively; Fig. 5f). In contrast, the two unimodal bases show distinct responses across task conditions (Fig. 5g). Lower-unimodal expression is lower during sad recall than during rumination and distraction, whereas higher-unimodal expression tends to decline from sad recall to distraction (Fig. 5d). Two of the three scanners show a significant basis-by-condition interaction (paired *t*-tests; BH-adjusted *q* = 0.00086–0.0093; Fig. 5g).

These results demonstrate the transferability of the shared functional architecture to unseen connectomes and reveal two distinct patterns of state-dependent functional reconfiguration: graded changes along the cortical hierarchy between rest and task states, and selective modulation of unimodal expression across task conditions. Meanwhile, idiosyncratic fingerprints are preserved in residual connectivity across mental states and scanners.

### 2.5 Clinical differences and symptom-associated changes preferentially involve higher hierarchical levels

To examine the clinical relevance of hierarchical expression, we compared expression profiles across 967 patients with MDD, 232 with BD, and 422 HC from ten acquisition sites. Group differences at baseline occur primarily at higher levels of the cortical hierarchy (Fig. 6a). Transmodal association expression differs between MDD and HC (*t* = 2.59, *P* = 0.0098), while intermediate hierarchical expression is lower in MDD than in HC (*t* = −3.76, *P* = 0.00018) and in BD than in HC (*t* = −2.28, *P* = 0.023).

**Fig 6.**
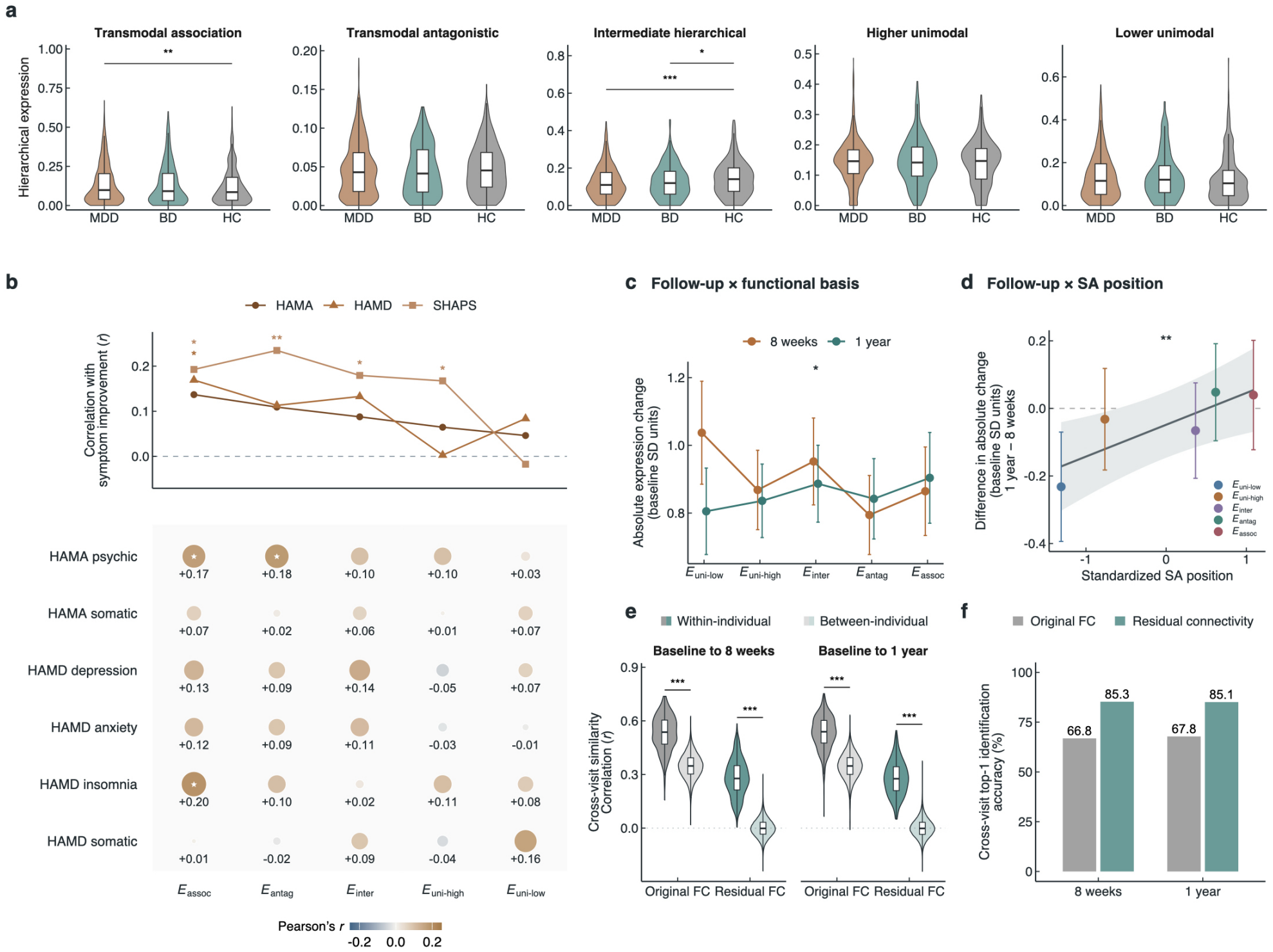
Hierarchical expression reflects clinical variation while individual fingerprints persist over time. **a,** Baseline hierarchical expression across major depressive disorder (MDD; *n* = 967), bipolar disorder (BD; *n* = 232) and healthy controls (HC; *n* = 422). Violin plots show coefficient distributions, with horizontal brackets indicating significant pairwise differences. **b,** Associations between absolute changes in hierarchical expression and symptom improvement at one year. The upper panel shows Pearson correlations with total scores on the Hamilton Anxiety Rating Scale (HAMA), Hamilton Depression Rating Scale (HAMD) and Snaith–Hamilton Pleasure Scale (SHAPS). The lower panel shows correlations with HAMA psychic and somatic anxiety (*n* = 140 for each) and HAMD depression, anxiety, insomnia and somatic symptom dimensions (see Methods for item groupings). Circle size and colour indicate the magnitude and direction of correlations, respectively. Coloured asterisks in the upper panel and white stars in the lower panel indicate significant associations. **c,** Longitudinal changes in hierarchical expression at 8 weeks and one year in 147 participants with MDD. Absolute coefficient changes were normalized to the site- and basis-specific baseline standard deviation. Points indicate means and error bars show 95% confidence intervals (CIs). **d,** Hierarchical organization of longitudinal changes. Differences in absolute coefficient changes between one year and 8 weeks are plotted against standardized sensory–association (SA) positions, increasing towards the transmodal end. Points show mean differences with 95% CIs; the fitted line and shaded band indicate the estimated time-by-SA interaction and its 95% CI. **e,** Cross-visit similarity of original functional connectivity (FC) and residual connectivity between baseline and 8 weeks (*n* = 380 pairs) and between baseline and one year (*n* = 446 pairs). Dark and pale violins show the distributions of within- and between-individual Pearson correlations, respectively. Brackets indicate two-sided paired *t*-tests comparing each participant’s self-match correlation with their mean correlation with other participants (*^***^P <* 0.001). **f,** Cross-visit top-1 identification accuracy for original FC and residual connectivity. Bars show accuracy averaged across the two matching directions. Embedded box plots in **a** indicate medians and interquartile ranges, with whiskers extending to the most extreme observations within 1.5 times the interquartile range. Significance in **a** was assessed using two-sided Welch’s *t*-tests and in **b** using two-sided Pearson correlation tests. Interactions in **c,d** were tested using participant-clustered robust standard errors. Significance annotations in **a–d** are uncorrected (*^*^P <* 0.05, *^**^P <* 0.01, *^***^P <* 0.001); asterisks in **c,d** indicate overall interactions.

We next examined whether changes in hierarchical expression were associated with clinical improvement over one year in 142 patients (107 with MDD and 35 with BD; *n* = 139–142 across symptom measures; Fig. 6b). Across the five functional bases, correlations between absolute coefficient changes and reductions in total scores on the 17-item Hamilton Depression Rating Scale (HAMD), 14-item Hamilton Anxiety Rating Scale (HAMA) and Snaith–Hamilton Pleasure Scale (SHAPS) tend to weaken from the transmodal to the unimodal end of the cortical hierarchy. This pattern is particularly evident for SHAPS, with greater changes in both transmodal antagonistic and association expression associated with larger improvements (*r* = 0.235, *P* = 0.00522 and *r* = 0.193, *P* = 0.0225, respectively). Beyond total scores, changes in transmodal association expression correlate with improvements in HAMD insomnia (*r* = 0.197, *P* = 0.0190). Improvements in HAMA psychic anxiety correlate with changes in both transmodal association (*r* = 0.172, *P* = 0.0416) and antagonistic expression (*r* = 0.182, *P* = 0.0312; *n* = 140 for both).

To characterize how functional changes evolved along the cortical hierarchy over time, we compared eight-week and one-year assessments in the same 147 patients with MDD. The distribution of absolute coefficient changes differs significantly between follow-up intervals (time-by-basis interaction, *F* = 2.76, *P* = 0.0299; Fig. 6c). Lower-unimodal expression shows the largest difference, with absolute changes decreasing from 1.037 baseline standard deviations at eight weeks to 0.805 at one year (*P* = 0.00527). More broadly, the difference in absolute changes between one year and eight weeks increases toward the transmodal end of the SA axis (time-by-hierarchical-position interaction, *β* = 0.094, 95% confidence interval [0.026, 0.162], *P* = 0.00692; Fig. 6d). This pattern suggests that short-term functional changes are relatively more pronounced at unimodal levels, whereas longer-term changes are relatively more prominent at transmodal levels.

Despite these longitudinal changes, individual fingerprints remain identifiable across both follow-up intervals. At eight weeks (*n* = 380) and one year (*n* = 446), residual connectivity retains positive within-individual similarity (mean *r* = 0.282 and 0.278, respectively), while between-individual similarity remains near zero (Fig. 6e). Residual connectivity also consistently outperforms original FC in individual identification, achieving 85.3% versus 66.8% accuracy at eight weeks and 85.1% versus 67.8% at one year (Fig. 6f).

These findings reveal a preferential involvement of higher hierarchical levels in clinical differences and symptom-associated functional changes, as well as a timescale-dependent shift in functional reconfiguration from relatively greater unimodal changes at eight weeks to greater transmodal involvement at one year. Meanwhile, idiosyncratic fingerprints are preserved in residual connectivity across both follow-up intervals.

## 3 Discussion

Understanding how connectome individuality is organized is essential for investigating how brains differ. Here, we decompose individual connectomes and establish a link between individuality and the cortical hierarchy. Within the shared architecture defined by five functional bases, hierarchical expression provides a common reference for reliable comparisons, whereas beyond this architecture, residual connectivity preserves idiosyncratic fingerprints that enable accurate identification. Our findings provide a shared, neurobiologically grounded framework for investigating functional variation at the macroscale.

A central contribution of our study is to extend the organizing role of the cortical hierarchy to connectome individuality. Previously established as a unifying principle^12,23^ across cortical microarchitecture,^15,16,24^ structural connectivity^17,25^ and functional dynamics,^18,19^ this hierarchy also provides a framework for understanding how individual connectomes are organized. We establish this link through the identification of five functional bases systematically ordered along the SA axis, with network topologies shifting from star-like configurations at the transmodal end to mesh-like configurations toward the unimodal end. At the transmodal end, the default mode, limbic and control networks form an association-centered hub connecting extensively with external-processing networks, whereas interactions among the latter remain relatively weak. At intermediate levels, connectivity is predominantly confined within individual functional networks, while unimodal bases exhibit more distributed interactions among external-processing networks. This functional organization is mirrored by the association of transmodal, intermediate and unimodal bases with distinct structural connectome harmonics,^26^ accompanied by a stepwise reduction in prefrontal cortical weighting. These convergent features suggest a progressive shift from connectivity patterns involving higher-order association cortex toward those dominated by unimodal systems, providing a neurobiological basis for understanding how connectome individuality is organized along the cortical hierarchy.

Another key finding is the dissociation of complementary properties of connectome individuality. Since the discovery of connectome fingerprinting,^1^ considerable effort has been devoted to improving individual identification.^27–30^ However, greater identifiability does not necessarily translate into more reliable comparisons.^6,31,32^ Across halves of the same scan, residual connectivity shows the highest identifiability and the lowest within-individual consistency of the three representations, whereas hierarchical expression shows the reverse pattern. This suggests that prioritizing individual discriminability may come at the expense of measurement consistency, introducing greater uncertainty into comparisons between individuals. On the other hand, comparability imposes more stringent requirements than consistency alone. It requires a representation to capture both within-individual consistency and between-individual differences. Gradient-derived measures provide a clear example: despite their high within-individual consistency, they remain highly similar across individuals. Consequently, although functional gradients exhibit variation across broad age ranges,^13,14^ their sensitivity to individual differences may be limited within narrower age ranges. By contrast, hierarchical expression provides a more reliable basis for macroscale comparisons by achieving greater differentiation between individuals while retaining high within-individual consistency.

In addressing the fundamental question of how individual brains can be meaningfully compared, the hierarchical expression profiles offer a new perspective. Conventional FC analyses typically focus on individual connections or predefined networks,^8,33,34^ often yielding heterogeneous increases and decreases that are difficult to integrate into a coherent account of whole-brain differences. By contrast, each functional basis in our framework represents a global connectivity pattern, allowing individual brains to be compared directly in terms of how strongly these bases are expressed at different levels of the cortical hierarchy. On the other hand, although dimensionality reduction and decomposition of population-level FC have been widely explored,^35–38^ establishing their reproducibility and neurobiological relevance remains a challenge. The stability of the five functional bases across populations, acquisition sites and parcellations, together with their biologically grounded hierarchical organization, supports their use as a shared reference for comparing individual connectomes. This moves whole-brain comparisons beyond isolated connectivity differences or abstract decomposition coefficients towards understanding how functional organization varies along the cortical hierarchy.

Our findings also raise a broader question of how group differences in functional connectomes should be characterized. Previous studies have used group-specific components or gradient representations to characterize differences in functional organization across populations.^39–41^ Yet the high correspondence of functional bases across age, sex and diagnostic groups suggests that much of this architecture is shared, making differential expression within a common reference space a potentially more informative basis for comparison. The utility of this perspective extends beyond group differences to functional changes across mental states and during depression treatment. Both settings reveal systematic variation along the SA axis. Rest–task reconfiguration is most pronounced at transmodal levels and progressively diminishes towards unimodal levels, while associations between longitudinal changes in hierarchical expression and symptom improvement show a similar tendency. Nevertheless, unimodal bases exhibit more condition-specific responses, and clinical associations vary across symptom dimensions. Longitudinal analyses further show that the hierarchical distribution of functional changes differs between eight-week and one-year follow-ups, suggesting that functional reconfiguration also depends on timescale.

The recurrence of hierarchy-dependent variation across these distinct settings raises a broader possibility: whole-brain functional reconfiguration may be a widespread feature of brain dynamics,^19,42,43^ organized along the cortical hierarchy rather than confined to individual regions or functional networks. This possibility extends the potential applications of hierarchical expression beyond the settings examined here. To facilitate broader application, we established an out-of-sample projection approach that allows individual expression profiles to be estimated using fixed functional bases. In the discovery cohort, least-squares projection closely reproduces the original expression coefficients. We then used the fixed bases to estimate expression coefficients in the independent dataset. This capability is particularly valuable for studies with limited sample sizes, where independently estimated functional bases may be unstable. By making a common hierarchical reference accessible across datasets, this approach opens opportunities to investigate whole-brain functional variation across diverse experimental and clinical contexts.

Several limitations warrant consideration. First, the functional bases were derived from FC without global signal regression (GSR) and should not be directly applied to GSR-processed data, as GSR alters the distribution of functional connectivity, particularly the balance between positive and negative correlations.^44,45^ Second, although the correspondence with structural connectome harmonics derived from diffusion MRI provides convergent evidence for the hierarchical organization of the functional bases, these bases were derived entirely from functional connectivity rather than structural connectivity. Their structural harmonic associations therefore support a neurobiological interpretation but do not establish the structural mechanisms underlying their organization. Finally, whereas the mental-state analyses reveal clear patterns of hierarchical functional reconfiguration, associations between longitudinal changes in hierarchical expression and clinical improvement are relatively modest. These findings suggest potential clinical relevance but do not yet establish the predictive utility or causal significance of hierarchical expression. Further validation across preprocessing strategies, experimental conditions and independent longitudinal cohorts will be important for determining the broader applicability and biological significance of these findings.

Our findings establish a link between connectome individuality and the cortical hierarchy, revealing two complementary properties of individual functional organization. Hierarchical expression provides a common reference for meaningful comparisons, whereas residual connectivity preserves the idiosyncratic fingerprints that distinguish individual brains. This distinction offers a new perspective on how functional connectomes differ across individuals and change over time within a shared macroscale architecture.

## 4 Methods

### 4.1 Study design and datasets

The primary imaging sample was drawn from the Prospective Cohort Study of Depression (PROUD), a multicentre prospective study in China that recruited participants with major depressive disorder (MDD), participants with bipolar disorder (BD), and healthy controls (HC).^20^ The present analysis included 3,156 resting-state functional MRI scans from ten acquisition sites, spanning baseline and follow-up assessments. A discovery sample of 518 participants from Site 1 was used to derive the shared functional bases. Data from the remaining sites were used to evaluate their generalizability across populations and acquisition settings and to investigate individual functional variation in cross-sectional and longitudinal analyses. Extended Data Table 1 summarizes available age and sex data by site group (panel C) and clinical scale scores by diagnosis (panel D).

The baseline clinical analyses included 967 participants with MDD, 232 with BD, and 422 HC. In PROUD, patients with MDD who met the general eligibility criteria but did not meet the additional criteria for the precision medicine cohort (PMC) entered the naturalistic observation cohort (NOC). The imaging dataset included 125 baseline scans from the NOC, reported separately in Extended Data Table 1, panel B, and excluded from the three-group comparison in Fig. 6a. Longitudinal associations between hierarchical expression and symptom improvement were examined in 142 patients (107 with MDD and 35 with BD) with baseline and one-year assessments. Changes in hierarchical expression across eight-week and one-year follow-ups were further examined in 147 patients with MDD. Longitudinal individual identification was evaluated using 380 baseline–eight-week and 446 baseline–one-year scan pairs. Analysis-specific sample sizes varied according to the availability of imaging and clinical data.

MDD and BD diagnoses were established according to the Diagnostic and Statistical Manual of Mental Disorders, Fifth Edition, by two experienced psychiatrists. Under the PROUD protocol, the minimum age for enrolment in the MDD cohort was 16 years, and eligibility for the PMC was restricted to participants aged 18–65 years. Exclusion criteria included other psychiatric disorders, major medical illnesses, neurological trauma, substance or alcohol abuse, and contraindications to MRI scanning. Healthy controls had no history of psychiatric disorders.

All participants in the primary multisite cohort provided written informed consent. The study was approved by the Human Research and Ethics Committee of Beijing Anding Hospital, Capital Medical University (approval nos. 2020-106, 2022-14, and keyan-2020128FS-2), and was conducted in accordance with the Declaration of Helsinki.

An independent, publicly available repeated-measures dataset, the RMP Rumination fMRI Dataset,^21,22^ comprising 492 scans from 41 participants, was used to evaluate the transferability of the framework across scanners and mental states. The experimental protocol and analysis procedures are described in Section 4.10.

### 4.2 MRI acquisition and preprocessing

Structural and resting-state functional MRI data were acquired across ten sites. The documented acquisition protocol used a 3-T Siemens scanner, with T1-weighted structural images acquired using a magnetization-prepared rapid gradient-echo sequence (repetition time (TR) = 2,530 ms; echo time (TE) = 1.85 ms; 1-mm isotropic resolution) and functional images acquired using gradient-echo echo-planar imaging (TR/TE = 2,000/30 ms; 200 volumes). During resting-state scanning, participants were instructed to remain awake and rest quietly.

Resting-state fMRI data were preprocessed using PhiPipe.^46^ The first five volumes were discarded, followed by head-motion correction, slice-timing correction, and registration to individual structural images. Nuisance regression included head-motion parameters and white-matter and cerebrospinal-fluid signals, together with censoring of motion-contaminated volumes. Temporal filtering was performed between 0.01 and 0.10 Hz, without global signal regression. The preprocessed images were normalized to MNI152 template space, and regional time series were extracted using the Schaefer 400-parcel atlas. Additional analyses used the Schaefer 100-, Schaefer 200-, and Power 264-parcel atlases to evaluate parcellation generalizability. The same preprocessing procedures were applied to the independent repeated-measures dataset, with regional time series extracted using the Schaefer 100-parcel atlas.

Diffusion MRI-derived structural connectivity matrices were obtained from probabilistic tractography outputs. Individual matrices comprised 100 Schaefer cortical parcels and 14 subcortical regions, with the latter excluded from subsequent analyses. A group-level structural connectome was constructed by retaining connections present in at least 60% of individual matrices and averaging their nonzero weights. The resulting weighted matrix was symmetrized, with diagonal elements set to zero, and used for structural connectome harmonic analysis (Section 4.6).

### 4.3 Derivation of population-level functional bases

For each scan, functional connectivity (FC) was calculated as the Pearson correlation between regional blood oxygen level-dependent (BOLD) time series, without Fisher *z* transformation. The upper-triangular elements of each FC matrix, excluding the diagonal, were vectorized, yielding 79,800 unique connections for the Schaefer 400-parcel atlas. These vectors were assembled into a matrix **V** ∈ℝ*^E×N^*, where *E* = *P* (*P* −1)/2 denotes the number of connections for *P* parcels and *N* the number of scans. To characterize positive and negative connectivity separately, the FC matrix was partitioned elementwise as

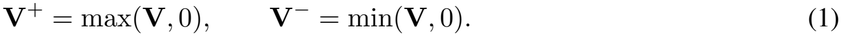

#### 4.3.1 Non-negative functional bases

The non-negative FC matrix was decomposed using non-negative matrix factorization (NMF) as

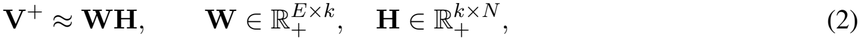

where the columns of **W** represent population-level connectivity patterns (functional bases), and **H** contains their corresponding expression coefficients across scans. Candidate model orders *k* = 3, …, 8 were evaluated, with five NMF runs per model order. The number of functional bases was determined using the Consistent-Distinctive Index (CDI), which balances reproducibility and distinctiveness across independent samples.

#### 4.3.2 Consistent-Distinctive Index

The CDI was developed to identify the largest set of functional bases that could be reliably distinguished across independent samples. For each candidate model order, functional bases were independently estimated from two non-overlapping halves of the discovery cohort (*n* = 259 each). Their correspondence was quantified using Pearson correlations between vectorized connectivity patterns, with one-to-one matching determined by the Hungarian algorithm. Given the resulting cross-sample correlation matrix **R** and optimal assignment *π*, CDI is defined as

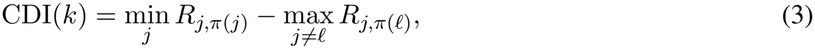

where the first term represents the weakest correspondence between matched bases and the second term represents the strongest similarity between unmatched bases. A positive CDI indicates that all matched bases are more similar to their corresponding counterparts than to any unmatched basis, whereas a negative CDI indicates a loss of unambiguous one-to-one correspondence. The model order maximizing CDI was selected for subsequent analyses. The same procedure was applied to the Schaefer 100-, Schaefer 200-, Schaefer 400-, and Power 264-parcel atlases to assess the consistency of model-order selection across parcellations.

#### 4.3.3 Negative functional basis and coefficient scaling

Because standard NMF is restricted to non-negative data, negative connectivity was represented separately. For each scan *i*, the negative FC vector **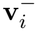** retained the original negative correlations, with non-negative entries set to zero. A complementary antagonistic basis was constructed by averaging these vectors across the reference sample:

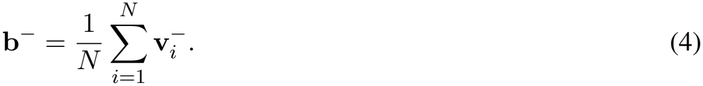

To bring its magnitude closer to those of the NMF-derived bases, the antagonistic basis was rescaled by a fixed factor of *s* = 25, yielding **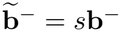**. Its expression coefficient for each scan was estimated by ordinary least-squares projection:

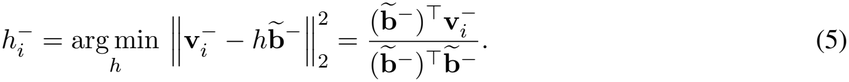

This rescaling changes the numerical magnitude of the antagonistic coefficient without altering the reconstructed negative connectivity pattern.

### 4.4 Reproducibility and generalizability of functional bases

Local reproducibility was evaluated by comparing the functional bases independently derived from two non-overlapping halves of the discovery cohort. A 20 × 20 window was moved across the reconstructed 400 ×400 connectivity matrices in steps of 10 parcels. Within each window, connectivity weights were vectorized and correlated between matched bases, yielding 1,521 local correlations per basis.

Sample-size dependence was assessed by deriving functional bases from progressively larger samples (*n* = 20–500, in increments of 20) and comparing them with the full reference solution using Pearson correlations. For the non-negative bases, NMF was independently fitted at each sample size, followed by component matching. For the negative basis, 500 scans were randomly sampled without replacement, and mean negative FC patterns were computed from progressively larger nested subsets and correlated with the reference basis. Generalizability across populations was examined by independently deriving functional bases in subgroups defined by sex, age (divided at 25 years), and diagnosis (MDD, BD, and HC). Correspondence with the reference bases was assessed using Pearson correlations between matched connectivity patterns, with the negative basis evaluated separately.

Cross-site generalizability was assessed by independently deriving four non-negative bases at each validation site and comparing them with the reference solution. We used baseline scans alone at Site 3 and pooled baseline and follow-up scans within each of the other validation sites to compensate for their smaller baseline samples. NMF was fitted with three runs per site after excluding scans with missing connectivity values.

Atlas generalizability was further evaluated by comparing functional bases derived using the Schaefer 400- and Power 264-parcel atlases. To accommodate differences in parcellation, connectivity patterns were summarized into six common functional network classes: visual, somatomotor, dorsal attention, salience/ventral attention, control, and default mode. Corresponding systems in the Power atlas were combined or reassigned to these classes, with unmapped systems excluded. Each basis was represented by a 6 × 6 network-level connectivity matrix, with within-network weights averaged over unique connections and between-network weights averaged across the corresponding network pairs. Similarity was quantified by Pearson correlation between the 36 matrix entries, and one-to-one correspondence was determined using the Hungarian algorithm to maximize absolute correlation.

### 4.5 Mapping functional bases onto cortical gradient space

Cortical functional gradients were derived from the group-average FC matrix. For each cortical region, connections below the 90th percentile of its connectivity profile were set to zero, and the resulting matrix was symmetrized by retaining the elementwise maximum of the matrix and its transpose. Cosine similarity was calculated between regional connectivity profiles, with negative similarities set to zero. Diffusion map embedding was then applied to the cosine-distance matrix (one minus cosine similarity), retaining the first three non-trivial gradients corresponding to the visual–somatosensory (VS), sensory–association (SA), and modulation–representation axes.

To map the functional bases onto this gradient space, each reconstructed basis matrix **B***_k_* was summarized by the mean connectivity weight of each region, *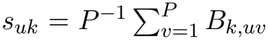*, where *P* is the number of cortical regions. For each basis, the 100 regions with the largest absolute weights were selected, and its position along each gradient was defined as their weighted centroid:

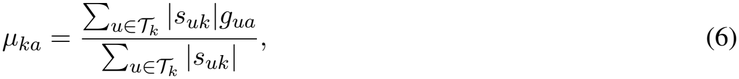

where *T_k_* denotes the selected regions and *g_ua_* is the gradient coordinate of region *u* along axis *a*. The resulting centroids were used to characterize the positions of the five functional bases in the VS–SA gradient space.

### 4.6 Mapping functional bases onto structural connectome harmonics

To examine the correspondence between functional bases and structural connectivity, connectome harmonics were derived from the group-level structural connectome using graph spectral decomposition. Given the weighted structural connectivity matrix **A** and its diagonal degree matrix **D**, the symmetric normalized graph Laplacian was defined as

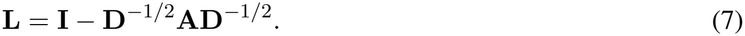

Eigendecomposition of **L** yielded a set of spatial harmonics ***ψ****_m_*, ordered by increasing eigenvalue *λ_m_*, representing progressively finer spatial variations over the structural connectome.

To characterize the harmonic composition of each functional basis, its 400 ×400 connectivity matrix was reduced to 100 ×100 by averaging non-overlapping 4 ×4 blocks. The diagonal of the reduced matrix was extracted as a 100-dimensional regional signal **s***_k_* and projected onto the structural harmonics. Harmonic power was defined as

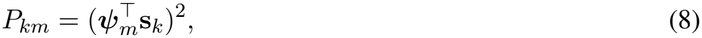

where *P_km_* denotes the power of functional basis *k* at harmonic mode *m*. The first, trivial harmonic was excluded, and the dominant harmonic for each basis was identified as the mode with the highest remaining power. To characterize differences in prefrontal involvement across the dominant harmonic modes, absolute harmonic weights were extracted from 24 prefrontal parcels in the Schaefer 100-parcel atlas and compared using two-sided paired *t*-tests.

### 4.7 Individual connectome representations and their evaluation

Individual FC was represented by hierarchical expression within the shared architecture and residual connectivity beyond it, with original FC retained as a reference for comparison. Hierarchical expression was quantified by five coefficients corresponding to the four non-negative functional bases and the antagonistic basis. Residual connectivity was defined as the difference between original FC and its five-basis reconstruction:

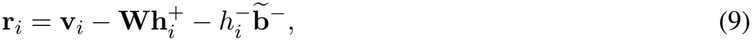

where **v***_i_* denotes the original FC vector, **W** contains the four non-negative bases, **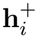** their expression coefficients, and **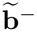** is the rescaled antagonistic basis with coefficient *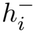*.

The three representations were evaluated for within-individual consistency, between-individual similarity, and identifiability using a within-scan split-half design in the discovery cohort (*n* = 518). Each resting-state BOLD time series was divided into two non-overlapping halves, from which FC and individual representations were independently derived. NMF was performed separately on the non-negative FC of each half, with corresponding bases aligned across solutions, whereas antagonistic coefficients were obtained by projection onto the negative basis. Pearson correlations between temporal halves were calculated for all participant pairs. Within- and between-individual similarities were summarized by their median correlations and their difference (Δ*r*). For participant-level comparisons, within-individual similarity was defined by the correlation between the two halves of the same scan, whereas between-individual similarity was averaged across correlations with all other participants in both matching directions.

Individual identifiability was assessed using bidirectional top-1 identification accuracy. For each participant, the representation from one temporal half was matched against all representations from the other half, with correct identification determined by the highest correlation. Tied top matches received fractional identification credit. Identification margins were defined as the difference between the self-match correlation and the highest non-self correlation.

To examine the spatial distribution of identifying information, identification was repeated using the 399 connections associated with each of the 400 cortical regions and, separately, 30 randomly sampled sets of 399 whole-brain connections. Identical connection sets were used for original FC and residual connectivity. Identification scores were averaged across matching directions for each participant and connection set, then summarized within the seven canonical Yeo networks or across regional and random connection sets. Two-sided paired *t*-tests were performed on participant-level similarities and identification scores (*n* = 518), with Benjamini–Hochberg correction within each comparison panel.

### 4.8 Comparison with alternative representations

The reproducibility of the functional bases and the properties of individual representations were compared with principal component analysis (PCA), independent component analysis (ICA), dictionary learning, Semi-NMF, and Joint-NMF. Each method was evaluated using five components. PCA retained the first five principal components of the FC matrix, whereas ICA was applied after dimensionality reduction to a five-component subspace. Semi-NMF accommodated signed connectivity through unconstrained spatial bases and non-negative coefficients, while Joint-NMF jointly decomposed the positive and negative connectivity magnitudes using shared coefficients. Dictionary learning represented signed FC using five spatial atoms and participant-specific sparse coefficients. Basis reproducibility was assessed by independently estimating each model in two non-overlapping participant subsets and calculating Pearson correlations between matched components. Correspondence was established using the Hungarian algorithm, with component signs aligned where appropriate.

For individual-level comparisons, each method was applied independently to FC derived from the two temporal halves of each scan. The resulting coefficient profiles were evaluated using the same within- and between-individual correlation framework as hierarchical expression. Functional gradient-derived measures provided an additional benchmark. Individual gradients were estimated from each temporal half using diffusion map embedding and aligned to a group-level reference through orthogonal Procrustes rotation. The ranges between the 5th and 95th percentiles along the first three gradients, together with the mean Euclidean distance of cortical regions from their centroid in three-dimensional gradient space, defined a four-dimensional individual representation.

### 4.9 Projection onto fixed functional bases

To estimate hierarchical expression in unseen connectomes without re-estimating the shared functional bases, individual FC was projected onto the fixed reference bases using ordinary least squares. For non-negative connectivity, the four coefficients were estimated as

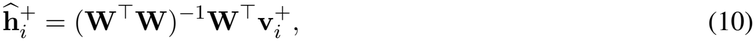

where **W** contains the four reference bases and 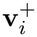 denotes the non-negative FC vector. The antagonistic coefficient was obtained separately by projection onto the negative basis, as described above. Agreement between projected and NMF-derived coefficients was evaluated in the discovery cohort (*n* = 518) using Pearson correlations between the corresponding four-dimensional coefficient profiles.

### 4.10 Independent validation across scanners and mental states

The independent repeated-measures dataset comprised four experimental conditions—rest, sad autobiographical recall, rumination, and distraction—acquired across three MRI scanners. Each condition lasted approximately eight minutes. Rest and sad recall preceded rumination and distraction, whose order was counterbalanced.

fMRI data underwent the same PhiPipe preprocessing procedures as the primary cohort (Section 4.2), without global signal regression. Regional time series were extracted using the Schaefer 100-parcel atlas, and Pearson correlations were calculated to obtain 4,950 unique connections per scan. Hierarchical expression profiles and residual connectivity were estimated using the fixed Schaefer 100 functional bases. The antagonistic coefficients were sign-reversed to represent the strength of negative connectivity with positive values.

Cross-scanner consistency of hierarchical expression was evaluated separately for each mental state and scanner pair. Pearson correlations between the five-dimensional expression profiles of all 41 participants yielded a 41 × 41 similarity matrix. For each participant, within-individual similarity was defined by the corresponding diagonal entry, whereas between-individual similarity was defined as the median correlation with the other 40 participants after averaging reciprocal cross-scanner comparisons. Differences were assessed using two-sided paired Wilcoxon signed-rank tests, with Benjamini–Hochberg correction across the 12 scanner-pair-by-state comparisons.

Cross-scanner identifiability was evaluated for original FC, hierarchical expression, and residual connectivity across ten unique within-state and cross-state combinations. Top-1 identification required the self-match correlation to exceed all non-self correlations. Identification scores were averaged within participants across the three scanner pairs and both matching directions, yielding six comparisons per participant for within-state matching and twelve for cross-state matching, including both state-to-scanner assignments. Mean identification accuracy was calculated across participants, with 95% confidence intervals obtained from 5,000 bootstrap resamples of participant-level accuracies (*n* = 41) while holding the candidate set fixed. Differences between residual connectivity and original FC were assessed using two-sided paired *t*-tests, with Benjamini–Hochberg correction across ten state combinations.

State-dependent changes in hierarchical expression were examined using within-participant contrasts after centring each coefficient by its four-state mean within each scanner. Three contrasts were evaluated: rest versus the mean of the three task conditions, distraction versus the mean of sad recall and rumination, and sad recall versus the mean of rumination and distraction. Paired Cohen’s *d_z_* was calculated for each contrast and functional basis, and significance was assessed using two-sided paired *t*-tests with Benjamini–Hochberg correction across 15 comparisons per scanner. The hierarchical distribution of rest–task changes was characterized using absolute effect sizes across the five functional bases. Mean effects across scanners and 95% confidence intervals were estimated using participant-level bootstrap resampling.

To test whether the change in hierarchical expression from sad recall to distraction differed between the lower and higher unimodal bases (Fig. 5g), we calculated the change in each raw expression coefficient (distraction minus sad recall) for each participant and scanner. Within each scanner, we compared the changes in the two bases using a two-sided paired *t*-test across participants (*n* = 41). We applied the Benjamini–Hochberg correction across the three scanner-specific tests.

#### 4.11 Clinical and longitudinal analyses

For clinical analyses, data from Sites 2–10 were pooled to ensure sufficient sample size for stable estimation of functional bases. Individual hierarchical expression profiles were constructed using the corresponding functional bases. Baseline comparisons included 967 participants with MDD, 232 with BD, and 422 HC. Differences in expression coefficients between diagnostic groups were assessed using two-sided Welch’s *t*-tests.

Associations between longitudinal changes in hierarchical expression and symptom improvement were examined in 142 patients (107 with MDD and 35 with BD) with baseline and one-year assessments. For each functional basis, expression change was quantified as the absolute difference between baseline and follow-up coefficients. Symptom improvement was quantified using total scores on the 17-item Hamilton Depression Rating Scale (HAMD), 14-item Hamilton Anxiety Rating Scale (HAMA), and Snaith–Hamilton Pleasure Scale (SHAPS), together with four HAMD dimensions and two HAMA dimensions.

The HAMD dimensions comprised depression (items 1, 2, 3, 7 and 8), anxiety (items 9, 10, 11, 15 and 17), insomnia (items 4–6), and somatic symptoms (items 12–14 and 16), following a four-domain framework supported by previous factor-analytic research.^47^ The HAMA dimensions comprised psychic anxiety (items 1–6 and 14) and somatic anxiety (items 7–13).^48^ Each dimension score was calculated as the sum of its constituent items, whereas SHAPS was analyzed using its total score only. Improvement was defined as the baseline score minus the one-year follow-up score, with positive values indicating symptom reduction. Associations were assessed using two-sided Pearson correlations among participants with complete paired measurements for each coefficient–symptom comparison; both HAMA dimension analyses included 140 participants.

To characterize the temporal evolution of hierarchical expression, eight-week and one-year follow-ups were compared in the same 147 patients with MDD. For each functional basis, absolute coefficient changes from baseline were normalized by the corresponding site- and basis-specific baseline standard deviation:

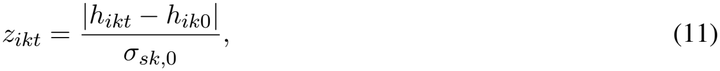

where *h_ikt_* denotes the expression coefficient of participant *i* for basis *k* at follow-up *t*, and *σ_sk,0_* is the baseline standard deviation at site *s*. The hierarchical distribution of longitudinal changes was examined using two linear models with follow-up time, functional basis, and their interaction. Basis was treated as a categorical factor in the first model and as a continuous SA coordinate in the second. The latter was derived from the basis-specific SA-gradient centroids, standardized across the five bases to zero mean and unit sample standard deviation. Both models included 1,470 observations from 147 participants across two follow-up intervals and five bases. Interaction effects were evaluated using Wald *F*-tests with participant-clustered robust standard errors, a finite-cluster correction, and 146 denominator degrees of freedom. The continuous model characterized how the difference in absolute expression changes between one year and eight weeks varied along the SA axis. Longitudinal individual identifiability was evaluated using 380 baseline–eight-week and 446 baseline–one-year scan pairs. Pearson correlations between baseline and follow-up original FC or residual connectivity were used to quantify within- and between-individual similarity. Top-1 identification accuracy was calculated in both matching directions and averaged within each follow-up interval.

### 4.12 Statistical analysis

Statistical analyses were conducted using R. Pearson correlations were used to assess connectivity-pattern correspondence, individual-profile similarity, and associations with symptom improvement. Group differences were examined using two-sided Welch’s *t*-tests, whereas matched observations were evaluated using paired *t*-tests or Wilcoxon signed-rank tests, as specified for each analysis. Longitudinal interactions were assessed using participant-clustered robust standard errors. Confidence intervals were estimated using participant-level bootstrap resampling where specified. Benjamini–Hochberg correction was applied within the predefined comparison families for individual-representation and mental-state analyses. Clinical comparisons and longitudinal interaction tests were reported without multiple-comparison adjustment. Statistical significance was defined as *P <* 0.05 or adjusted *q <* 0.05, as applicable.

## Data availability

The PROUD dataset is at present not publicly available due to restrictions related to participant privacy and informed consent. The RMP Rumination fMRI Dataset is publicly available at https://rfmri.org/RuminationfMRIData.

## Code availability

The custom code used for the analyses presented in this study, together with the five functional bases derived using the Schaefer 100- and 400-region parcellations, is available at https://github.com/wangzeyuandut-cloud/Functional_Connectome_Individuality.

## Acknowledgements

We thank all participants in the PROUD study and the investigators and research staff at the participating sites for their contributions to data collection.

## Author contributions

Z.W., X.L., J.Z. conceived and designed the study. Z.W., K.L., H.C. developed the methodology. Z.W. performed the analyses and visualization. J.Z., Y.Z., R.L., Y.F., D.L. contributed to data acquisition and clinical assessments. Y.S., G.W., X.L., J.Z. supervised the study. Z.W., X.L., Y.S. wrote the original draft. All authors reviewed and approved the manuscript.

