## Supplementary material for "Functional connectome individuality manifests as hierarchical expression and idiosyncratic fingerprints": figures

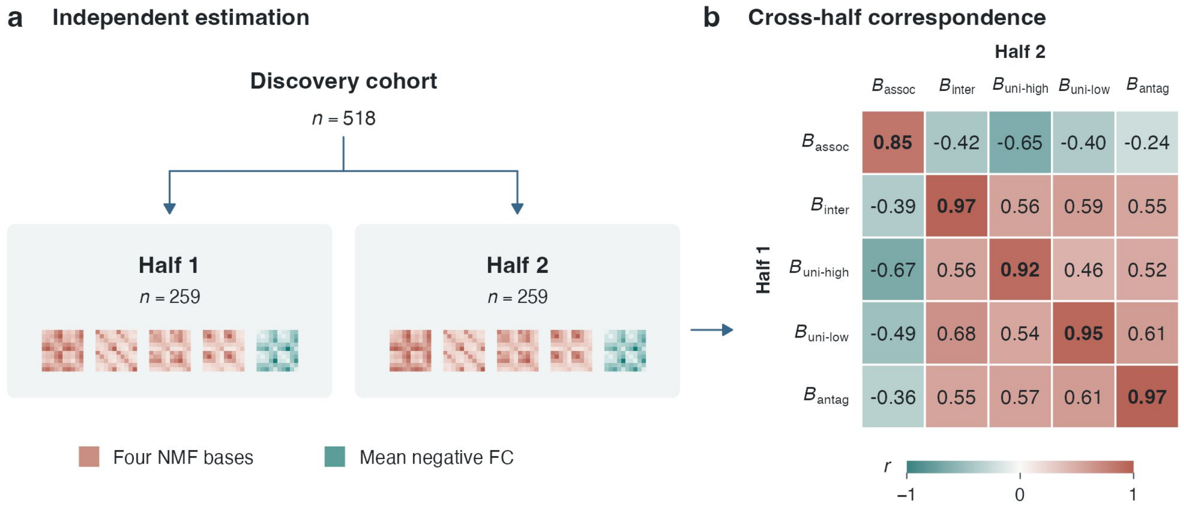


**Extended Data Fig. 1 | Split-half correspondence of the five functional bases. a,** The discovery cohort was split into two non-overlapping groups of 259 participants. Within each half, non-negative matrix factorization (NMF) yielded four bases from non-negative functional connectivity (FC), and averaging negative FC yielded the antagonistic basis. **b,** Pearson correlations between the vectorized basis maps from the two halves. Matched bases lie on the diagonal ($r = 0.85$–$0.97$).

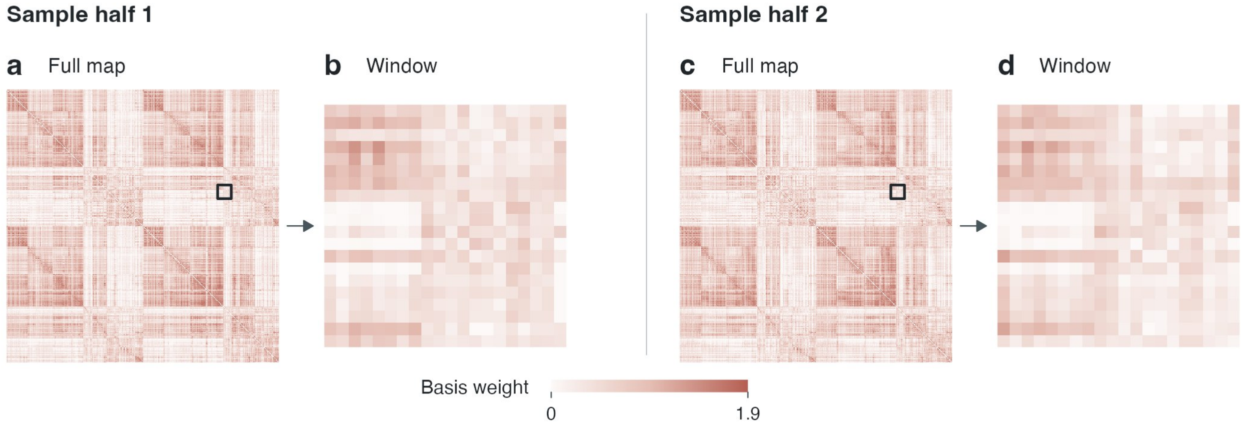


**Extended Data Fig. 2 | Sliding-window comparison of the higher unimodal basis across sample halves. a,c,** Full basis weight matrices for halves 1 and 2. Outlines mark the same $20 \times 20$ window in each $400 \times 400$ matrix (rows 141–160, columns 311–330). **b,d,** Enlarged views of the marked windows, shown on the same colour scale. Main Fig. 2g summarizes the correlations at all 1,521 window positions for each basis.

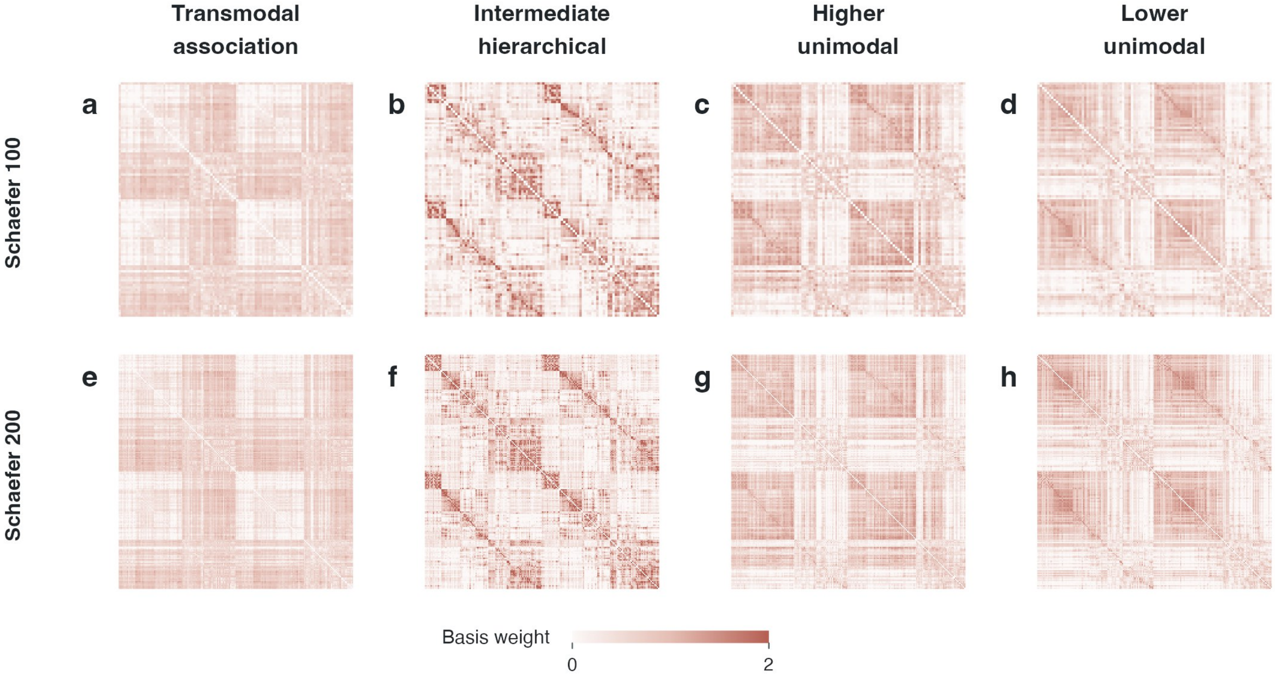


**Extended Data Fig. 3 | Functional basis weight maps under the Schaefer 100- and 200-region parcellations.** Each column shows the same non-negative basis under Schaefer 100 (**a–d**) and Schaefer 200 (**e–h**). All panels share a colour scale. Main Fig. 2a–d shows the corresponding Schaefer 400 maps.

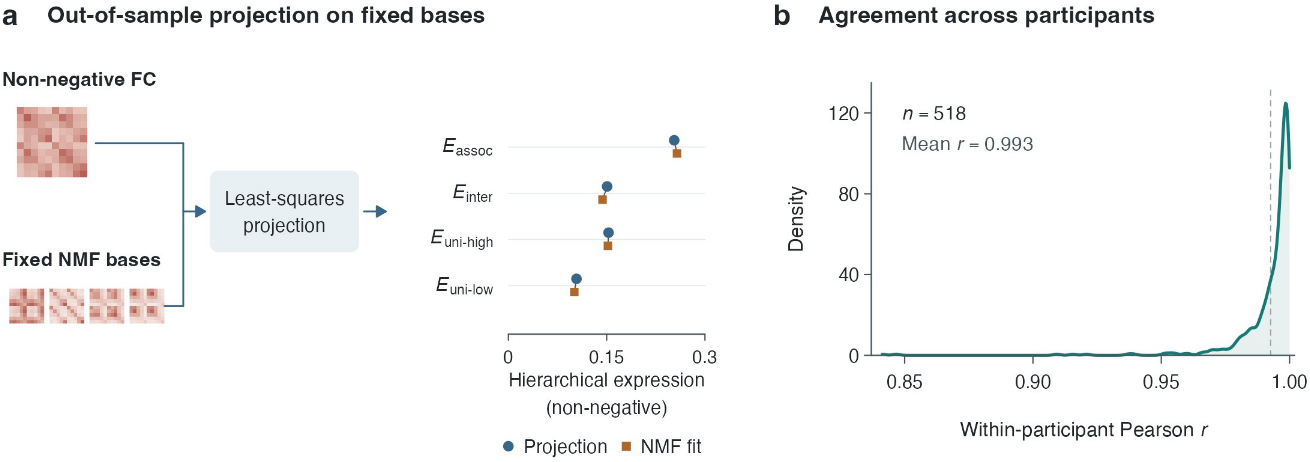


**Extended Data Fig. 4 | Agreement between projection-derived and NMF-derived expression coefficients.** **a,** Four coefficients from the discovery NMF fit are compared with those obtained by least-squares projection of the same participant’s non-negative FC onto the four fixed bases. Circles and squares show paired estimates for one participant across four bases. **b,** For each participant, Pearson $r$ compares the four NMF estimates with the four projection estimates. The distribution shows these correlations across the discovery cohort ($n = 518$, mean $r = 0.993$, s.d. $= 0.014$). The dashed line marks the mean.
