## Supplementary material for "Functional connectome individuality manifests as hierarchical expression and idiosyncratic fingerprints": tables

### Extended Data Table 1. Imaging sample composition and available demographic and clinical characteristics

#### A. Participants and scans by site and visit

| Site | Participants per site | All scans | Baseline | 8 weeks | 1 year | Other |
|---|---:|---:|---:|---:|---:|---:|
| Site 1 | 519 | 1,041 | 509 | 160 | 185 | 187 |
| Site 2 | 116 | 190 | 113 | 54 | 18 | 5 |
| Site 3 | 414 | 797 | 398 | 121 | 157 | 121 |
| Site 4 | 137 | 198 | 126 | 9 | 41 | 22 |
| Site 5 | 88 | 92 | 77 | 2 | 2 | 11 |
| Site 6 | 222 | 317 | 208 | 33 | 52 | 24 |
| Site 7 | 238 | 256 | 231 | 3 | 3 | 19 |
| Site 8 | 40 | 50 | 36 | 0 | 0 | 14 |
| Site 9 | 107 | 118 | 107 | 8 | 3 | 0 |
| Site 10 | 91 | 97 | 82 | 0 | 9 | 6 |
| **Total** | **1,972** | **3,156** | **1,887** | **390** | **470** | **409** |

#### B. Baseline scans by clinical analysis group and record status

| | Groups in Fig. 6a | | | Other baseline records | | |
|---|---:|---:|---:|---:|---:|---:|
| Site | MDD | BD | HC | MDD (NOC) | FC quality flag | Unclassified |
| Site 1 | 229 | 75 | 158 | 46 | 1 | 0 |
| Site 2 | 113 | 0 | 0 | 0 | 0 | 0 |
| Site 3 | 181 | 74 | 88 | 0 | 4 | 51 |
| Site 4 | 35 | 30 | 47 | 0 | 4 | 10 |
| Site 5 | 34 | 6 | 36 | 0 | 1 | 0 |
| Site 6 | 97 | 24 | 83 | 0 | 0 | 4 |
| Site 7 | 137 | 0 | 10 | 79 | 4 | 1 |
| Site 8 | 0 | 0 | 0 | 0 | 0 | 36 |
| Site 9 | 84 | 23 | 0 | 0 | 0 | 0 |
| Site 10 | 57 | 0 | 0 | 0 | 25 | 0 |
| **Total** | **967** | **232** | **422** | **125** | **39** | **102** |

MDD, major depressive disorder. BD, bipolar disorder. HC, healthy controls. NOC, naturalistic observation cohort. FC, functional connectivity.

### Extended Data Table 1. Continued

#### C. Demographic characteristics of the Fig. 6a baseline cohort

| | | Age, years | Female | Male |
| --- | ---: | ---: | ---: | ---: |
| Site group | Participants | mean ± SD ($n$) | $n/N$ (%) | $n/N$ (%) |
| Site 1 | 462 | 27.02 ± 7.27 (459) | 305/462 (66.0%) | 157/462 (34.0%) |
| Sites 2–10 | 1,159 | 28.31 ± 9.33 (428) | 259/422 (61.4%) | 163/422 (38.6%) |

SD, standard deviation.

#### D. Baseline clinical scores in the MDD and BD groups in Fig. 6a

| Clinical measure | MDD, mean ± SD ($n$) | BD, mean ± SD ($n$) |
| --- | ---: | ---: |
| HAMD total | 20.22 ± 3.96 (515) | 19.68 ± 4.15 (139) |
| HAMA total | 18.20 ± 6.43 (512) | 18.43 ± 6.28 (139) |
| SHAPS total | 33.07 ± 6.31 (499) | 31.75 ± 6.42 (138) |

HAMD, Hamilton Depression Rating Scale. HAMA, Hamilton Anxiety Rating Scale. SHAPS, Snaith–Hamilton Pleasure Scale.
